# Graph-based decomposition of natural products into candidate biosynthetic units

**DOI:** 10.64898/2026.12.08.772264

**Authors:** G. Mattia Lo Piccolo, Alex Hall, Juan Luis Gonzalez, Marta Franco-Benito, Akanksha Mishra, Manuel Salvador

## Abstract

Natural products are often built from recurring biosynthetic units, yet the organisation of these building blocks is not readily apparent from molecular structure alone. Existing molecular representations capture structural relatedness but provide limited access to this underlying compositional organisation. Here, we introduce Geass, a deterministic molecular disassembly framework that applies biosynthetically informed cleavage rules to convert natural products into connectivity-preserving graphs of candidate biosynthetic units. The resulting units are annotated against a Metabolic Reference Space (MRS) by exact matching followed, where needed, by MAP4-based similarity assignment to putative metabolite analogues. For related compounds, molecular graphs can be integrated into variational representations that retain conserved biosynthetic-unit organisation alongside molecule-specific variation. Applied to 36,387 filtered microbially derived natural products from the Natural Products Atlas, Geass resolved 22,165 compounds (60.9%) into multiple units. Fragmentation coverage varied markedly across natural product classes, with higher coverage for peptide- and carbohydrate-related compounds and lower coverage for terpenoids. Similarity-based assignment increased the proportion of fragmented compounds with fully annotated graphs from 4.5% to 31.2%. In a focused catecholate siderophore case study, Geass recovered known scaffold organisation, distinguished compound-specific modifications and related variation in biosynthetic-unit composition to differences in assembly-line organisation.

**Scientific Contribution:** Unlike conventional atom-level approaches, Geass provides a scalable framework for analysing conserved biosynthetic-unit organisation and compound-specific diversification across natural products. The Geass source code and documentation are available at https://github.com/mattialpg/geass.

## Introduction

Natural products are structurally complex molecules whose architectures reflect the logic of their biological assembly [1]. Many are synthesised from recurring biochemical precursors or modular biosynthetic units, which are further diversified through enzymatic tailoring, rearrangements and variations in biosynthetic module organisation [2–5]. These transformations can obscure biosynthetic-unit boundaries to varying degrees across natural product classes, complicating the identification of constituent precursors from the final molecular structure, particularly when the corresponding pathways are incompletely characterised.

Relating structurally diverse natural products requires computational approaches that can identify shared assembly features across different molecular architectures. Conventional similarity methods, such as fingerprint similarity and maximum common substructure searches, quantify structural relatedness but do not explicitly resolve molecules into their constituent biosynthetic building blocks [6, 7]. Molecular fragmentation offers an alternative by decomposing complex structures into smaller, chemically meaningful units that can be compared across compounds. Retrosynthetic methods such as RECAP and BRICS generate synthetically useful fragments, but their cleavage logic is not designed to reflect natural-product assembly [8, 9].

Several tools incorporate biosynthetic knowledge to analyse specific classes of natural products. Among these, rBAN represents nonribosomal peptides as monomer graphs, while GRAPE decomposes nonribosomal peptides and polyketides into biosynthetically relevant components [10, 11]. Building on rBAN-derived representations, Nerpa further links nonribosomal peptide structures to candidate biosynthetic gene clusters [12]. Metabolic Disassembler adopts a broader, reference-guided approach to identifying biosynthetic units in natural products. It matches known biosynthetic units and their transformed derivatives to substructures of a target molecule, then evaluates and ranks compatible combinations to identify plausible decompositions [13].

Here, we introduce Geass, an extensible molecular disassembly framework that adopts a complementary strategy by identifying candidate biosynthetic units directly from molecular structures rather than through combinations of predefined building blocks. Geass applies selective, biosynthetically informed cleavage rules to generate chemically complete units while preserving their original connectivity in a molecular graph. Geass then annotates the resulting units against a broad biochemical reference space, using exact matching followed, where necessary, by structural similarity to known metabolites. For related natural products, these annotated molecular graphs can be integrated into variational graphs that capture conserved biosynthetic-unit arrangements while retaining molecule-specific modifications as distinct nodes and connections. Where pathway information is available, these structural patterns can also be associated with known enzymes or assembly-line modules, allowing molecular variation to be interpreted in relation to the underlying biosynthetic machinery. Together, these representations provide a unified framework for examining conserved biosynthetic organisation and structural diversification across natural product families.

We evaluate Geass through complementary large-scale analyses and a focused case study. We first apply the framework to the Natural Products Atlas to characterise the chemical scope of the current cleavage model and the annotation coverage of the resulting biosynthetic-unit representations. We then benchmark Geass against existing fragmentation methods in terms of runtime, valid-output coverage and fragmentation granularity. Finally, we analyse a structurally related set of catecholate siderophores with well-characterised pathways as a focused test of biological interpretability and family-level comparison.

## Computational Methods

### Reaction templates

Geass uses a curated reaction-template library to identify bonds eligible for cleavage during molecular decomposition. Each template is implemented as a reaction SMARTS rule with explicit atom mapping. On the reactant side, recursive SMARTS define the local chemical environment in which cleavage is permitted, allowing structural constraints to extend beyond the atoms directly involved in the bond-breaking event. The product side defines the resulting connectivity changes and product structures. For simplicity, templates are named after the corresponding forward biosynthetic transformations, although the SMARTS rules encode the reverse cleavage events required for decomposition.

The library comprises two reaction classes with distinct roles. Assembly reactions correspond to biosynthetic bond-forming events that connect larger structural units. The current set covers amide, ester and thioester linkages, O-, N- and C-glycosidic bonds, imine- and iminol-related connections, aromatic cross-links and heterocycle-associated bonds. Cleavage of these connections yields chemically complete species that can be treated directly as candidate biosynthetic units.

Tailoring reactions reverse enzymatic modifications that transfer small chemical groups onto an existing scaffold. The current set includes cleavage rules that reverse O-, N- and S-methylation, acetylation, prenylation, sulphation and phosphorylation. These reactions release the transferred moieties rather than complete donor molecules, with a dummy atom retained to mark the original attachment point.

The current library covers selected assembly and tailoring transformations relevant to modular natural products and can be extended with additional rules to encompass subclasses, pathways or biosynthetic transformations not represented in the current implementation. The complete reaction-template library is available in the GitHub repository.

### The Metabolic Reference Space

To support annotation of biosynthetic units, the Metabolic Reference Space (MRS) was assembled from KEGG (release 118.1) [14] and the LIPID MAPS Structure Database (accessed 1 May 2026) [15]. KEGG was selected for its broad coverage of curated compounds involved in metabolic pathways, while LIPID MAPS was included to extend the representation of lipid-derived structures. Together, these databases provide a broad biochemical reference space for annotating the candidate biosynthetic units independently identified through Geass fragmentation.

Each reference entry retained its original KEGG or LIPID MAPS identifier, which was propagated during downstream annotation and graph construction. All entries were processed with RDKit (version 2022.9.4) [16] using a common filtering and standardisation workflow. Structures with valence errors or containing atoms other than H, C, N, O, F, P, S, Cl, Br and I were removed. Valid structures were then normalised to ensure consistent structure matching by selecting the largest connected component, applying RDKit cleanup and neutralising formal charges. The resulting MRS comprised 61,684 reference entries, including 16,352 KEGG entries and 45,332 LIPID MAPS entries.

### Molecular decomposition and annotation

Molecular decomposition begins with a single RDKit substructure-matching step in which the input compound is compared with the reactant-side patterns of the reaction library. During this initial scan, Geass identifies all template-compatible cleavage sites in the original structure and tracks them throughout subsequent decomposition. It then applies the corresponding RDKit reactions until all preidentified sites have been processed. Each bond-breaking event is recorded together with the associated reaction label and the original connectivity between the resulting components within the parent structure. If no cleavage sites are identified in the initial scan, the input compound remains intact and is carried forward as a single, undecomposed unit.

Candidate biosynthetic units recovered through decomposition are then annotated using a two-tier procedure. Each unit is first compared with the MRS structures using InChIKey, and identical structures receive the corresponding KEGG or LIPID MAPS identifier. Units not annotated at this first stage are subsequently evaluated against the reference space using MAP4 fingerprints, with the similarity between their MinHashed representations used to estimate Jaccard similarity [17]. For each unresolved unit, the best-matching reference entry is identified, and its identifier is assigned only when the corresponding similarity exceeds a predefined operational threshold. This second stage extends annotation to units lacking an exact reference match by associating them with their closest structural analogues in the MRS. Unlike direct matches, however, these assignments indicate structural resemblance to known metabolites without establishing their chemical identity or confirming a direct biosynthetic precursor relationship.

Transferred moieties released by tailoring reactions are handled separately from the two-tier annotation procedure. Since these units correspond to transferred chemical groups rather than complete molecules, they are assigned predefined KEGG identifiers associated with representative biochemical donors. These assignments provide biochemical context without establishing structural identity with the referenced metabolites or identifying the specific donors involved in the corresponding biosynthetic pathways.

### Molecular and variational graphs

Candidate biosynthetic units and transferred tailoring moieties, together with their recorded cleavage relationships, are assembled into a molecular graph that preserves their organisation within the parent structure. Nodes represent these structural components and store their assigned reference identifiers and annotation status. Edges retain the original connectivity between components and record the reaction label associated with each cleavage event. Candidate biosynthetic units lacking a suitable MRS assignment are retained as unannotated nodes, allowing unresolved regions of the parent structure to remain explicitly represented.

To compare related compounds, Geass integrates their molecular graphs into a variational graph that captures shared and compound-specific features. Nodes from different molecules are matched using their assigned reference identifiers. When the same identifier occurs multiple times within a molecule, individual occurrences are matched across compounds according to their traversal order. This ensures that repeated units remain distinct, with each variational node representing at most one occurrence from each input molecule.

These correspondences allow the original connections between units to be preserved in the combined graph, distinguishing recurring structural features from those specific to individual compounds. Because node matching relies on reference identifiers, shared nodes may represent structurally similar rather than identical units when similarity-based annotation is involved. The resulting variational graph provides a family-level representation of conserved biosynthetic-unit organisation and differences in unit composition and connectivity.

### Natural Products Atlas analysis

The Natural Products Atlas 3.0 (NP Atlas v2024_09) [18] provided the dataset for the large-scale evaluation of Geass and definition of the similarity threshold. To ensure consistency with the annotation reference space, its entries were processed using the same filtering and standardisation workflow applied to the MRS, yielding a final dataset of 36,387 structures. All the compounds were additionally annotated with pathway-level classes using NPClassifier [19], providing the basis for the stratification of fragmentation outcomes across major natural product classes.

The resulting filtered dataset was first used to define the operational threshold for similarity-based annotation. All structures were decomposed as described above, and for each resulting unit the highest similarity score obtained against the MRS was recorded. The distribution of these best-match scores was then examined (Supplementary Fig. S1), and the 75th percentile was selected as the annotation threshold, corresponding to a MAP4 similarity score of 0.32. This criterion restricts similarity-based assignments to units showing relatively high structural similarity to MRS entries within the analysed dataset, without establishing a threshold for biochemical identity. Sensitivity analyses using nearby cutoffs (0.30–0.34) produced comparable qualitative outcomes, indicating that the results were not strongly dependent on the precise value selected. The 0.32 threshold was retained for all subsequent similarity-based assignments. Using this threshold, the full NP Atlas dataset was then analysed for fragmentation coverage, class-specific fragmentation outcomes and annotation performance. Fragmentation coverage was defined as the proportion of compounds that Geass resolved into two or more structural components, including candidate biosynthetic units and detached tailoring moieties.

Class-specific fragmentation patterns were evaluated across the pathway-level categories assigned by NPClassifier. For each pathway class, enrichment among fragmented compounds was assessed by comparing the fragmentation frequency within that class with the combined fragmentation frequency across all other classes. Odds ratios were calculated from the corresponding contingency tables and reported on their original scale, with log2-transformed values used for visualisation. Statistical significance was assessed using Fisher’s exact test, and the resulting P values were corrected for multiple comparisons across pathway classes using a false discovery rate procedure.

Annotation performance was evaluated at two levels. Compound-level coverage was defined as the proportion of structures containing at least one annotated unit, whereas graph-level completeness was measured as the fraction of units carrying an assignment. Both metrics were calculated using exact matches alone and after inclusion of similarity-based assignments.

Finally, Geass was benchmarked against BRICS and Metabolic Disassembler to compare computational performance, valid-output coverage and fragmentation granularity. A random subset of 10,000 NP Atlas compounds was selected and processed using serial execution. Per-molecule runtime was recorded, while valid-output coverage was defined as the proportion of processed compounds yielding a valid result, including structures retained intact when no fragmentation occurred. Fragmentation granularity was assessed using the number of fragments generated per molecule and the number of atoms per fragment, distinguishing valid single-fragment outputs from molecules decomposed into multiple fragments.

## Results and Discussion

### Application to the Natural Products Atlas

To evaluate the chemical scope of Geass, the framework was applied to the 36,387 filtered compounds from NP Atlas. Compounds were classified as fragmented when decomposition produced two or more candidate biosynthetic units, whereas structures without recognised cleavage sites were retained as single-unit graphs. The resulting distribution was used to assess the proportion of NP Atlas accessible to the current reaction-template library.

Of the analysed compounds, 22,165 (60.9%) were resolved into multiple candidate biosynthetic units, while 14,222 (39.1%) remained unfragmented (Fig. 1). Inspection of the unfragmented subset confirmed that all cases resulted from the absence of template-compatible bonds, with no failures occurring during product generation. The unfragmented fraction therefore reflects the chemical coverage of the current cleavage model rather than computational failures.

**Fig. 1.**
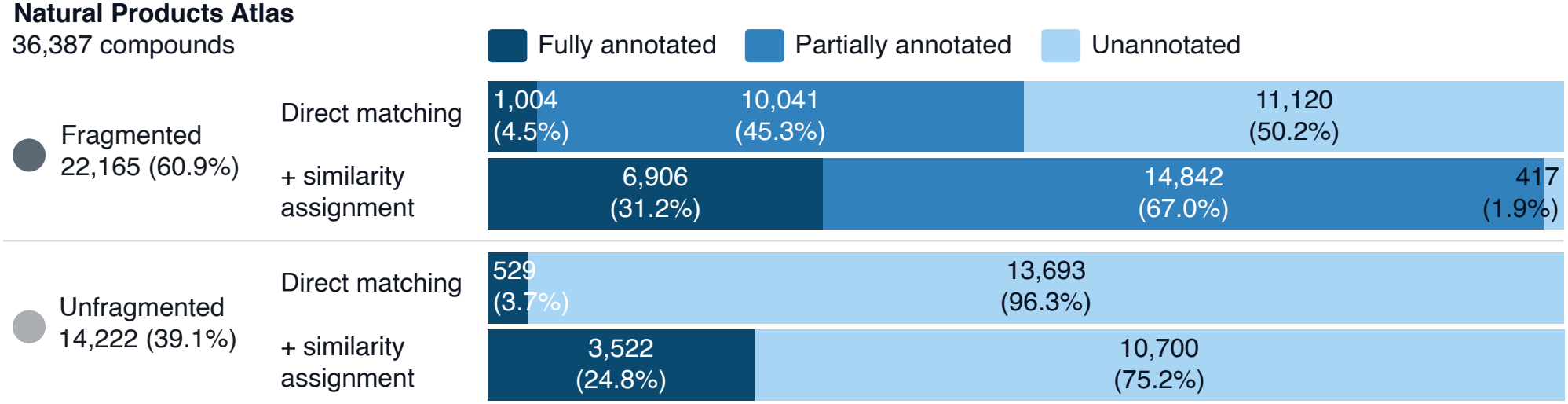
Compound-level fragmentation and annotation status of NP Atlas compounds. The left panel shows the division of the filtered NP Atlas collection into fragmented and unfragmented compounds. For each subset, paired stacked bar charts show annotation status using direct matching alone and after addition of similarity-based assignment.

To examine whether fragmentation propensity depended on biosynthetic origin, compounds were grouped according to their NPClassifier pathway classes. For each class, the frequency of fragmented and unfragmented compounds was compared with that of the remaining dataset, and the relative enrichment or depletion was expressed as an odds ratio (Supplementary Fig. S2; Supplementary Table S1).

Fragmentation frequencies varied markedly across pathway classes. Amino acids and peptides showed the strongest enrichment among fragmented compounds (odds ratio 11.68), consistent with the prevalence of amide, ester and related cleavable bonds in peptide-derived natural products. Carbohydrates were also enriched (odds ratio 4.41), whereas alkaloids showed little difference from the remaining classes (odds ratio 1.03). Polyketides and shikimates/phenylpropanoids likewise showed odds ratios close to 1 (0.98 and 1.12, respectively). By contrast, terpenoids were depleted from the fragmented subset (odds ratio 0.27), while fatty acids and compounds assigned to the “Other” pathways category were also under-represented (0.66 and 0.71, respectively; Supplementary Table S1). These differences are consistent with the selective recognition of biosynthetic-unit boundaries that remain structurally identifiable in the final molecule. In particular, cyclisation, rearrangement and other biosynthetic transformations can alter the local chemical environments of former assembly sites, making them less likely to match the current reaction templates.

To assess annotation coverage, the resulting molecular graphs were classified according to the proportion of biosynthetic units receiving an assignment. Fragmented compounds were categorised as fully annotated, partially annotated or unannotated when all, some or none of their units were assigned, respectively. Since unfragmented compounds are represented by single-node graphs, they could only be classified as annotated or unannotated. These categories were evaluated twice, first using direct matching alone and then after incorporating similarity-based assignments at the operational cutoff of 0.32.

Direct matching provided limited compound-level annotation coverage (Fig. 1). Among fragmented compounds, 4.5% were fully annotated, 45.3% were partially annotated and 50.2% remained unannotated. Similarly, only 3.7% of unfragmented compounds received a direct annotation. Incorporating similarity-based assignments increased the fully annotated fraction to 31.2% for fragmented compounds and the annotated fraction to 24.8% for unfragmented compounds. These increases show that similarity-based assignment substantially extended annotation coverage beyond exact reference matching.

To quantify annotation completeness beyond categorical classifications, we calculated the percentage of annotated biosynthetic units within each fragmented compound. The distributions obtained using direct matching alone and the combined annotation strategy were compared using empirical complementary cumulative distribution functions (ECCDFs). Each ECCDF represents the proportion of compounds reaching or exceeding a given annotation completeness threshold, allowing the effect of similarity-based assignment to be evaluated across different levels of graph annotation (Fig. 2).

**Fig. 2.**
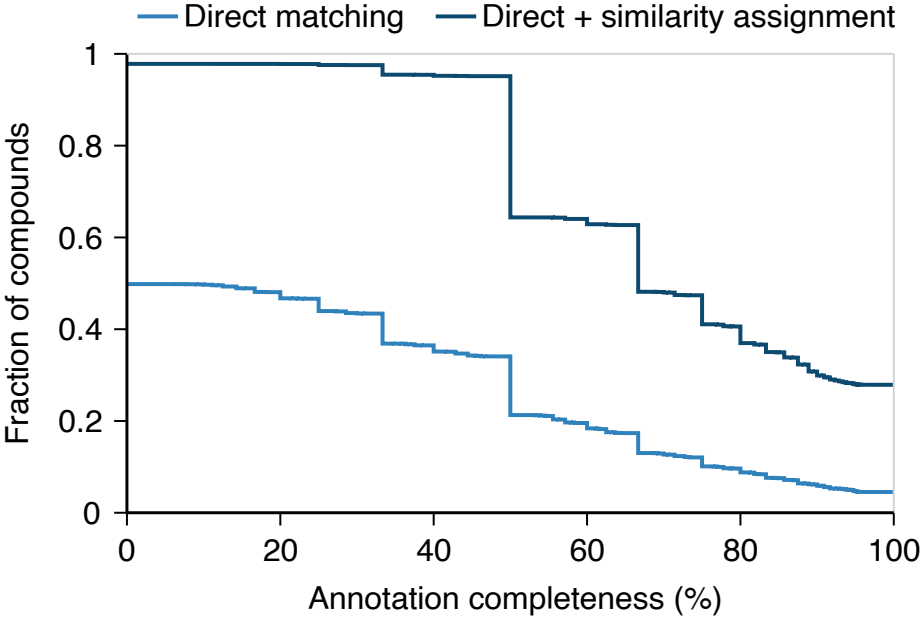
Biosynthetic-unit annotation completeness in fragmented NP Atlas compounds. The empirical complementary cumulative distribution functions (ECCDFs) show the proportion of compounds reaching or exceeding each percentage of annotated biosynthetic units. Curves compare direct matching alone with direct matching combined with similarity-based assignment.

The combined-strategy ECCDF remained above that obtained using direct matching alone across positive completeness thresholds. This indicates that similarity-based assignment improved annotation completeness throughout the distribution, rather than merely increasing the proportion of fully annotated graphs. The improvement therefore extends to compounds for which only part of the biosynthetic-unit organisation can be associated with reference metabolites.

Taken together, these results define two complementary aspects of Geass coverage within NP Atlas. Fragmentation depends on the recognition of template-compatible chemical environments, while annotation depends on the correspondence between the recovered units and the reference metabolite space. The observed class-dependent fragmentation patterns therefore delineate the chemical scope of the current cleavage model, whereas the improvement in annotation completeness demonstrates the contribution of similarity-based assignment to interpreting the resulting graphs. These findings support the intended use of Geass as a framework for recovering and annotating candidate biosynthetic-unit organisation, rather than as a general-purpose fragmentation algorithm designed to maximise molecular disconnections.

### Comparison to existing methods

Geass was benchmarked against BRICS and Metabolic Disassembler to assess computational performance, valid-output coverage and fragmentation granularity. Geass and BRICS runtime summaries use 10,000 measurements each. Metabolic Disassembler runtime summaries use 10,000 measurements. The distributions were summarised using median runtimes and standard deviations (Supplementary Table S2) and compared through empirical cumulative distribution functions (ECDFs) (Fig. 3A). Runtime measurements for Geass included both molecular fragmentation and annotation against the MRS, whereas BRICS and Metabolic Disassembler runtime comprised fragmentation alone.

**Fig. 3.**
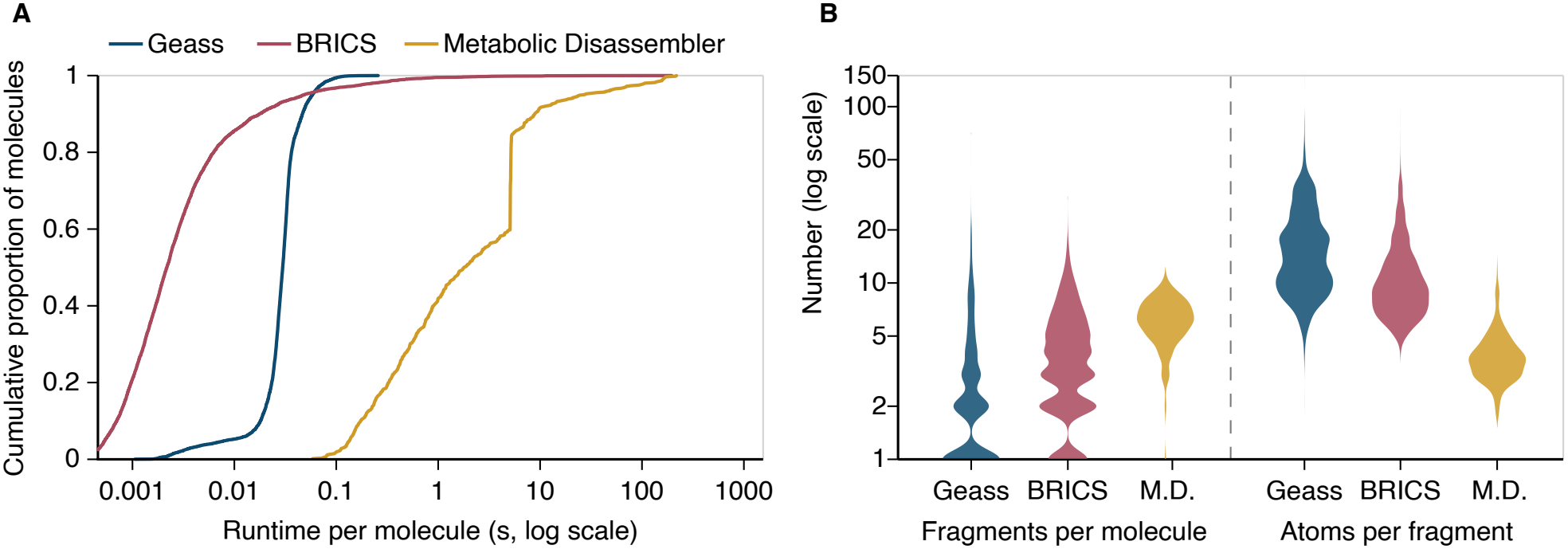
Runtime and fragmentation granularity of Geass, BRICS and Metabolic Disassembler. **A** Empirical cumulative distribution functions (ECDFs) of per-molecule runtime for the three methods, including unsuccessful executions. **B** Violin plots on a logarithmic y-axis, showing fragment counts per molecule and mean atoms per fragment for compounds yielding valid outputs.

BRICS was the fastest method, with a median runtime of 0.00217 s/molecule and a standard deviation of 2.1 s/molecule across individual-molecule runtimes. Geass showed intermediate performance, with a median runtime of 0.0298 s/molecule (SD 0.015 s/molecule). Metabolic Disassembler had a median runtime of 1.80 s/molecule (SD 26 s/molecule), with a maximum of 218.07 s. Its runtime summary uses 10,000 measurements. Geass maintained relatively low and consistent runtimes despite including the additional annotation stage, although the different processing stages included in each workflow should be considered when comparing computational performance.

Valid-output coverage was assessed separately by determining the proportion of benchmark compounds for which each method returned a valid result. This analysis was used to evaluate the applicability of each fragmentation procedure across the chemically diverse NP Atlas collection, independently of the number or size of fragments generated (Supplementary Table S2).

Geass and BRICS returned valid outputs for all 10,000 benchmark compounds. Metabolic Disassembler returned valid outputs for 4931 of 10,000 benchmark compounds, yielding 49.31% coverage. This lower coverage may partly reflect the broader chemical diversity of NP Atlas compared with the original evaluation dataset, which was restricted to selected KEGG secondary-metabolism pathways and excluded major terpenoid and polyketide classes [13].

To compare fragmentation granularity, the number of fragments generated per molecule and the mean number of atoms per fragment were examined for compounds yielding valid outputs. These distributions were used to characterise differences in the extent of molecular decomposition produced by each method (Supplementary Table S3 and Fig. 3B).

Geass produced the fewest fragments per molecule (mean 2.96; median 2), followed by BRICS (mean 4.21; median 4) and Metabolic Disassembler (mean 6.17; median 6). The opposite trend was observed for fragment size, with Geass generating the largest products (mean 16.6 atoms per fragment), followed by BRICS (11.3) and Metabolic Disassembler (3.92). These differences reflect the distinct decomposition strategies of the three methods. BRICS applies a broader set of retrosynthetically defined cleavage rules and retains dummy atoms at disconnection sites to support chemical recombination. Metabolic Disassembler identifies fragments through a biosynthetic-unit library and a fragmentation-tree procedure that can generate alternative decompositions. Geass instead applies selective biosynthetically informed cleavage rules to recover larger candidate biosynthetic units while preserving their original connectivity within the molecular graph. The comparison thus highlights differences not only in fragmentation granularity but also in the structural information retained for downstream biochemical interpretation.

### Case study: Catecholate siderophores

Catecholate siderophores were selected to assess whether Geass could recover conserved biosynthetic organisation across structurally related natural products. Four representative compounds were examined: enterobactin (**1**), a cyclic trilactone composed of three L-serine units, each linked to a 2,3-dihydroxybenzoate (DHB) group; salmochelin S4 (**2**), a glucosylated enterobactin derivative; cyclic trichrysobactin (**3**), a triscatecholate siderophore in which D-lysine spacers separate the DHB units from the trilactone core; and mirubactin (**4**), a structurally distinct siderophore containing arginine, two DHB units and a non-canonical *δ*-N-formyl-*δ*-N-hydroxyornithine (fhOrn) residue (Fig. 4). These compounds share DHB-derived catecholate motifs but differ in scaffold decoration, spacer insertion and biosynthetic-unit composition, providing a suitable test case for examining both conserved and variable features of their molecular organisation.

**Fig. 4.**
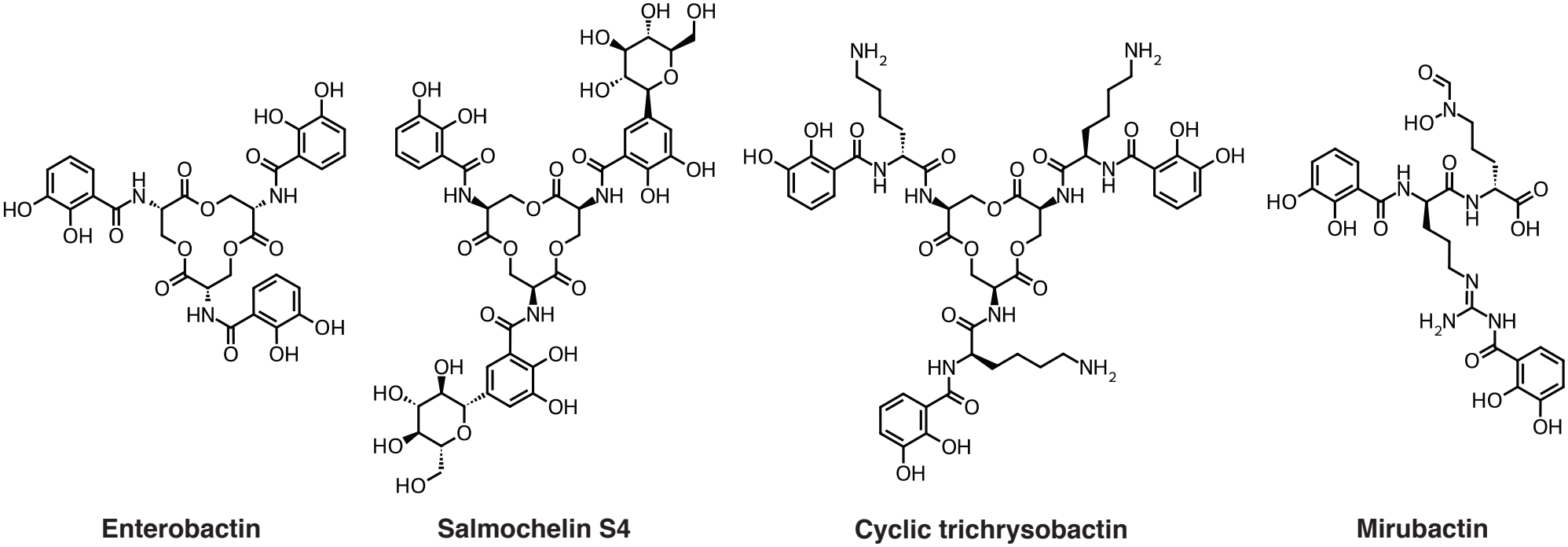
Structure of enterobactin (**1**), salmochelin S4 (**2**), cyclic trichrysobactin (**3**) and mirubactin (**4**).

Compounds **1**–**4** were fragmented, annotated and represented as molecular graphs using Geass to examine whether the recovered units and their connections reflected the known structural organisation of each siderophore. The fragmentation outputs were also compared with those obtained using BRICS and Metabolic Disassembler to assess differences in the molecular units recovered by each approach.

The comparison revealed substantial differences in the recognition of biosynthetically relevant cleavage sites (Supplementary Fig. S3). Geass consistently recovered chemically complete biosynthetic units, whereas BRICS fragmented amide linkages into smaller functional groups and separated the catechol rings from the carboxyl groups of the DHB units, while retaining the cyclic trilactone core. Metabolic Disassembler produced results for enterobactin and salmochelin S4 but failed to recover their expected biosynthetic-unit composition, generating benzaldehyde instead of DHB, incompletely recovering the serine units and producing deoxygenated glucose derivatives from the C-glycosidic linkages. No results were obtained for cyclic trichrysobactin or mirubactin. These differences highlight the importance of selective cleavage rules for preserving biosynthetic-unit integrity and chemically meaningful assembly boundaries.

Beyond recovering chemically complete biosynthetic units, the Geass-derived molecular graphs preserved their connectivity, allowing the structural organisation of each siderophore to be examined (Fig. 5). Enterobactin exhibited the canonical trilactone organisation, with L-serine units (C00065) linked to DHB moieties (C00196) through amide bonds. Salmochelin S4 retained this enterobactin-derived core, with two additional glucosyl units (C00221) attached through C-glycosidic linkages. Cyclic trichrysobactin similarly preserved the catecholate-serine organisation but incorporated D-lysine nodes (C00739) between the serine core and the DHB units. In contrast, mirubactin exhibited a distinct composition, comprising one D-arginine (C00792), two DHB units and one fhOrn residue, consistent with its reported chemical structure [20]. The fhOrn unit lacked an exact MRS match and was assigned by similarity to N5-hydroxy-L-ornithine (C20850), a structural analogue differing in formylation and stereochemistry.

**Fig. 5.**
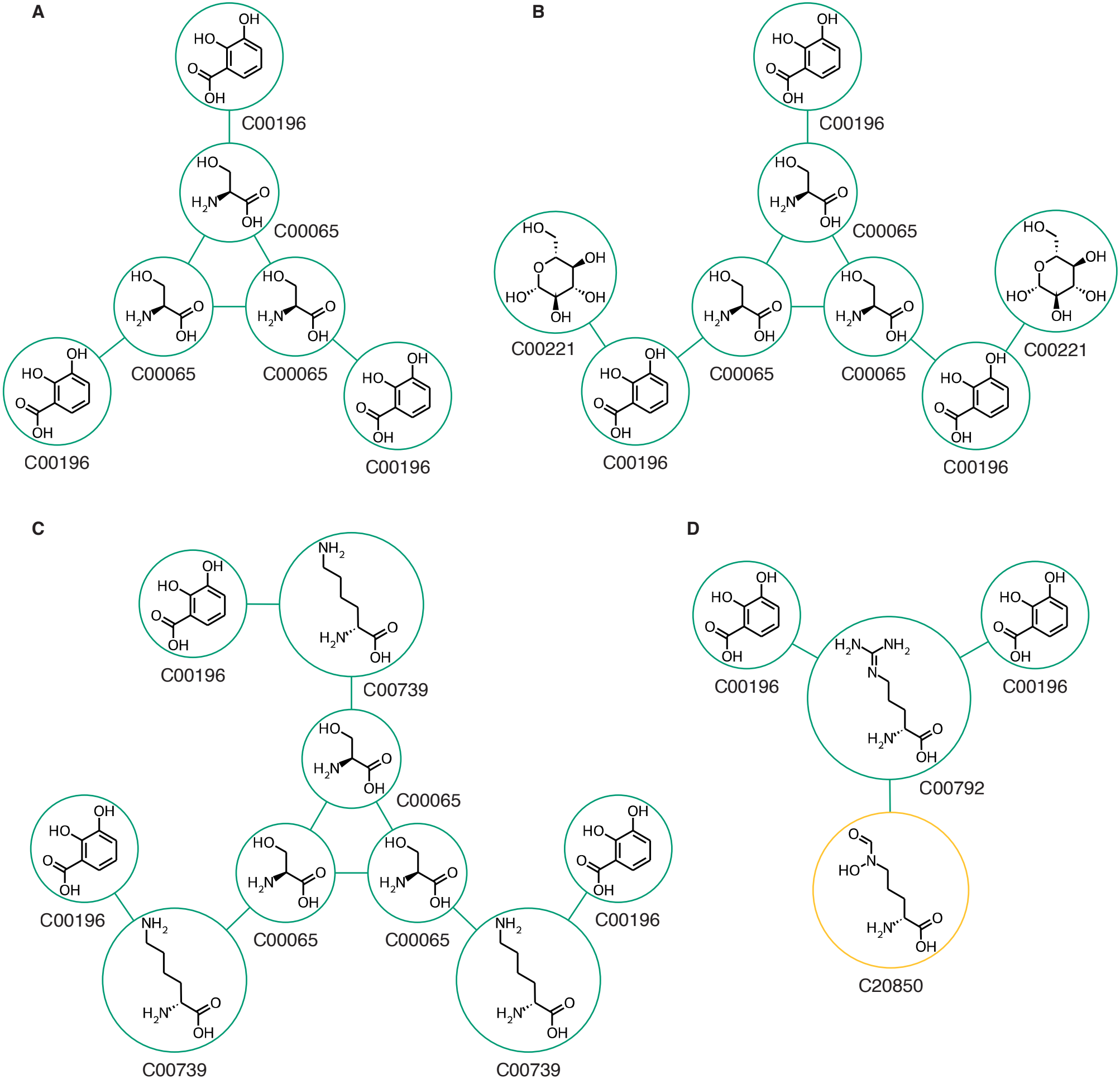
Molecular graphs of catecholate siderophores. Graphs of (**A**) enterobactin, (**B**) salmochelin S4, (**C**) cyclic trichrysobactin and (**D**) mirubactin. Nodes represent biosynthetic units recovered through fragmentation and are labelled with their corresponding KEGG or LIPID MAPS identifiers. Node colours indicate annotation status, with green denoting direct matches and yellow indicating similarity-based assignments. Edges represent the bonds cleaved during fragmentation.

The conservation of biosynthetic units across the structurally related siderophores was further examined by combining the molecular graphs of **1**–**3** into a variational graph (Fig. 6A). This representation identifies shared units and compound-specific extensions while preserving their connectivity. The resulting graph revealed a conserved organisation of repeated DHB and serine units, represented by the shared blue nodes, together with variable branches corresponding to the structural differences among the three compounds. Glucosyl nodes identified salmochelin-specific decorations, whereas lysine nodes marked the spacer insertions characteristic of cyclic trichrysobactin.

**Fig. 6.**
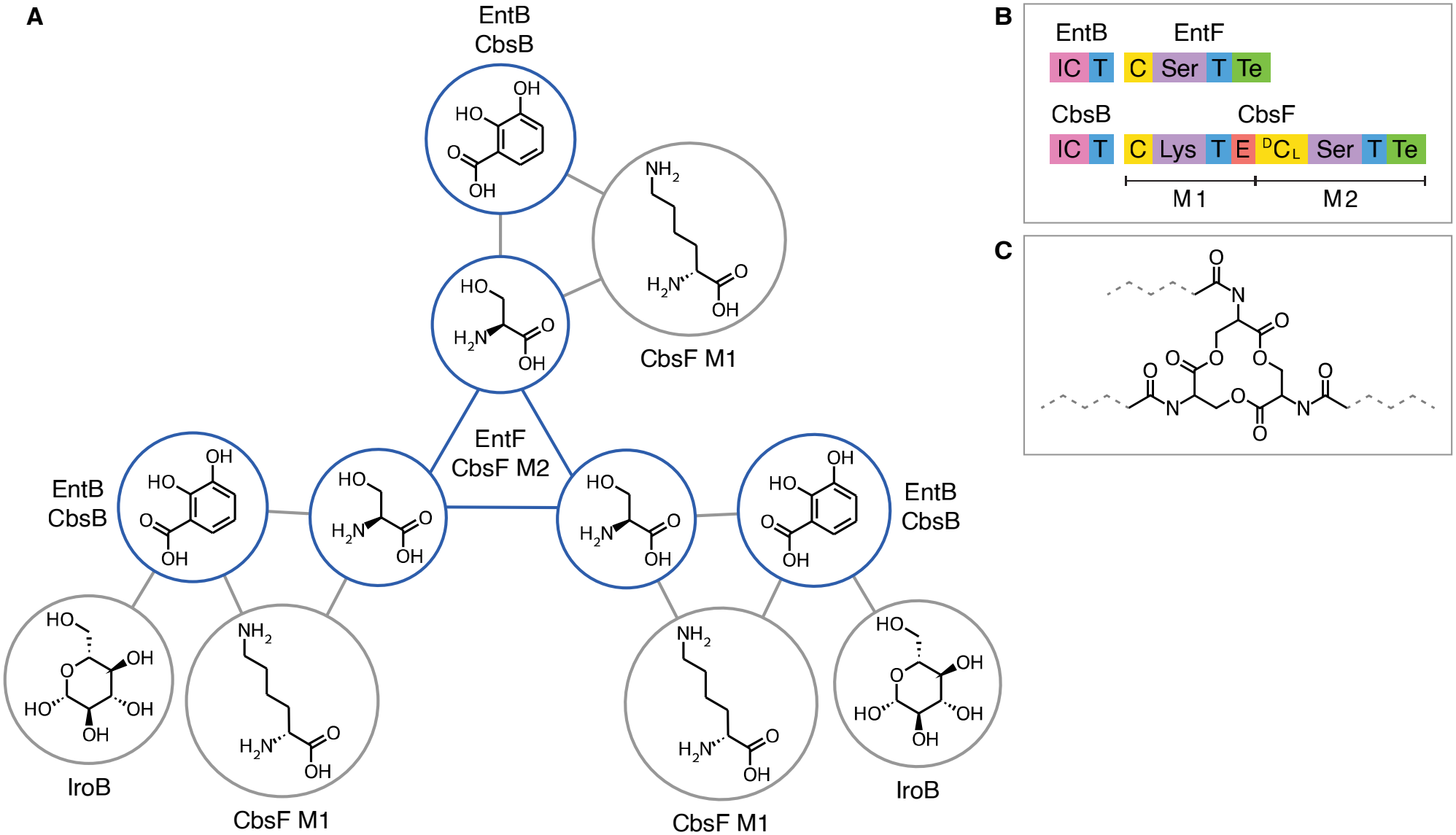
Variational graph and biosynthetic comparisons for catecholate siderophores. **A** Variational graph of compounds **1**–**3**, showing the conserved DHB–serine scaffold in blue and compound-specific extensions in grey. Node labels were manually assigned after graph generation to indicate associations with biosynthetic proteins, modules or tailoring enzymes. **B** Domain architecture of the EntB/EntF and CbsB/CbsF biosynthetic machineries, with adenylation domains represented by their respective amino acids. **C** Maximum common substructure of compounds **1**–**3**.

The organisation of conserved and variable graph regions could also be related to the known biosynthetic machinery. Accordingly, the variational graph was manually annotated with established enzyme assignments, and the corresponding modules involved in lysine and serine incorporation in cyclic trichrysobactin were compared with their domain architectures (Fig. 6B). The conserved DHB nodes were associated with EntB in enterobactin and CbsB in cyclic trichrysobactin, whereas the shared serine nodes corresponded to EntF and module M2 of CbsF, respectively. In enterobactin biosynthesis, EntB carries the activated DHB unit, while EntF incorporates L-serine and catalyses formation of the DHB–L-Ser amide linkage before iterative assembly and macrocyclisation. Salmochelin retains this biosynthetic core but undergoes additional IroB-mediated C-glucosylation, corresponding to the glucosyl branches in the variational graph. In cyclic trichrysobactin, CbsF contains two modules, with module M1 incorporating lysine and establishing its D configuration through epimerisation, while module M2 incorporates L-serine, producing the DHB–D-Lys–L-Ser organisation recovered in the graph.

These associations illustrate how conserved graph regions can be related to shared biosynthetic functions, whereas variable branches correspond to differences in assembly-line module architecture or tailoring activities. Although enzyme and module assignments were introduced after graph construction, the correspondence between molecular organisation and known biosynthetic machinery provides a basis for interpreting established pathways and formulating hypotheses about uncharacterised biosynthetic systems.

The advantages of this biosynthetic-unit representation were further examined through comparison with conventional atom-level maximum common substructure (MCS) analysis (Fig. 6C). For compounds **1**–**3**, the MCS recovered primarily the conserved serine-derived trilactone core and adjacent amide linkages, but did not capture the shared DHB units and their organisation within the different siderophore structures. Despite their common biosynthetic origin, differences in connectivity prevented these units from being recognised as part of a larger shared atom-level substructure. By contrast, the variational graph recovered the conserved DHB and serine units while explicitly representing the glucosyl decorations of salmochelin and the lysine spacer insertions of cyclic trichrysobactin. This comparison illustrates how representing molecules through chemically complete biosynthetic units and their connectivity can reveal organisational similarities obscured by differences in atomic connectivity, providing a complementary basis for comparative biosynthetic analysis.

### Scope and limitations

The results presented above indicate that Geass should be interpreted primarily as a representation framework rather than as a general-purpose fragmentation algorithm.

Its output is not intended to maximise the number of possible disconnections or to enumerate alternative biosynthetic routes. Instead, the method applies selective biosynthetically informed cleavage rules to recover candidate biosynthetic units and transferred tailoring moieties while preserving their organisation within the parent structure. This design also defines its chemical scope: compounds lacking template-compatible bonds remain intact, reflecting the current coverage of the cleavage model rather than failure during product generation. The class-dependent fragmentation observed across NP Atlas therefore identifies regions of natural product space in which biosynthetic-unit boundaries remain sufficiently recognisable to be recovered from the final molecular structure.

The reaction-template library can be extended to cover additional classes of biosynthetic transformations. However, such expansion is constrained by the requirement that additional cleavage sites occur within sufficiently distinctive local chemical environments to ensure selective recognition. This requirement complicates the direct transfer of reaction knowledge from broader biochemical resources. Rhea [21], KEGG and MetaCyc [22] provide extensive coverage of enzymatic transformations, but do not directly encode them as generalised reaction SMARTS applicable to new molecular structures. RetroRules represents an important exception, providing reaction SMARTS derived from individual biochemical reactions at multiple levels of specificity around the reaction centre Duigou et al. [23, 24]. These rules could provide a useful source of reaction knowledge for extending Geass, but would need to be evaluated and, where appropriate, generalised or combined into broader cleavage classes that retain sufficient structural specificity for selective application. This requirement for selective recognition defines both the current scope of the reaction library and the conditions under which it can be extended to additional biosynthetic transformations.

The annotation layer has a similarly defined scope. Direct matching provides identity-level links to MRS entries, whereas similarity-based assignment connects unmatched units to structurally related metabolites. Such assignments increase annotation coverage but should not be interpreted as confirmed biosynthetic precursor identities or as evidence that the structural differences between a unit and its assigned analogue can be explained by known tailoring transformations. They therefore represent putative analogue relationships, while unannotated nodes explicitly mark regions outside the current reference space. Future coupling of similarity-based annotation with reaction-based transformation paths could distinguish analogue relationships supported by interpretable biochemical transformations from those based on structural similarity alone. In both cases, retaining similarity-assigned and unannotated nodes within the graph localises annotation uncertainty rather than discarding unresolved regions of the structure.

## Conclusions

Geass provides a deterministic framework for decomposing natural products into candidate biosynthetic units and representing their organisation as connectivity-preserving molecular graphs. Application to the Natural Products Atlas demonstrated its applicability at dataset scale, resolving 60.9% of the filtered collection into multiple units, with marked differences in fragmentation coverage across natural product classes. Similarity-based assignment increased the proportion of fully annotated fragmented compounds from 4.5% to 31.2%, extending annotation beyond exact matches to structurally related reference metabolites.

Benchmarking against BRICS and Metabolic Disassembler revealed differences in computational performance, valid-output coverage and fragmentation granularity, reflecting the distinct decomposition strategies of these methods. In the catecholate siderophore case study, Geass recovered conserved biosynthetic-unit organisation and distinguished compound-specific modifications that were not captured by conventional atom-level MCS analysis. Furthermore, associating graph nodes with known biosynthetic enzymes and NRPS modules demonstrated how differences in unit composition can be interpreted in relation to the underlying biosynthetic machinery.

The applicability of Geass remains dependent on the structural recognisability of biosynthetic-unit boundaries, the coverage of the reaction-template library and the interpretative limits of similarity-based annotation. Within these boundaries, Geass provides a scalable framework for comparing natural products through their conserved biosynthetic-unit organisation and structural diversification, complementing conventional atom-level approaches with a representation that preserves the compositional relationships between molecular building blocks.

## List of abbreviations

BRICS: Breaking of Retrosynthetically Interesting Chemical Substructures;
DHB: 2,3-dihydroxybenzoate;
ECDF: empirical cumulative distribution function;
ECCDF: empirical complementary cumulative distribution function;
MCS: maximum common substructure;
MRS: Metabolic Reference Space;
NP Atlas: Natural Products Atlas;
NRPS: nonribosomal peptide synthetase.

## Supplementary information

Supplementary figures S1–3 and tables S1–3.

## Declarations

### Availability of data and materials

The input datasets and analysis files are archived in Zenodo at https://doi.org/10.5281/zenodo.24408690.

### Code availability

Geass source code is available on GitHub under the MIT License at https://github.com/mattialpg/geass. Its versioned Zenodo archive is available at https://doi.org/10.5281/zenodo.24408690.

### Authors’ contributions

MS conceived and supervised the study, and reviewed the manuscript. GMLP developed the code, conducted the experiments, analysed the data and wrote the manuscript. AH and JLG contributed code and conducted experiments. MFB and AM conducted complementary experiments.

## Acknowledgements

Not applicable.

---

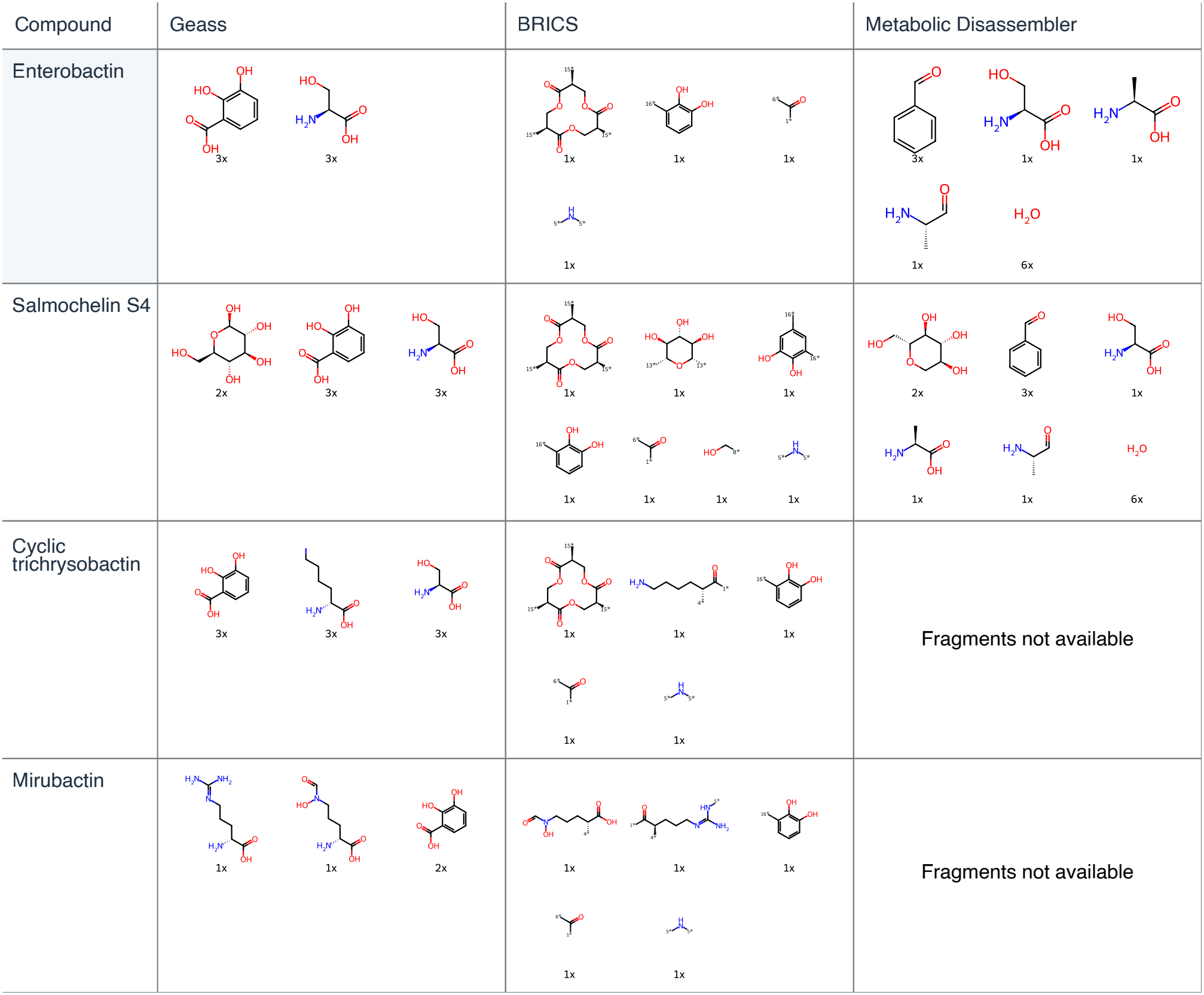

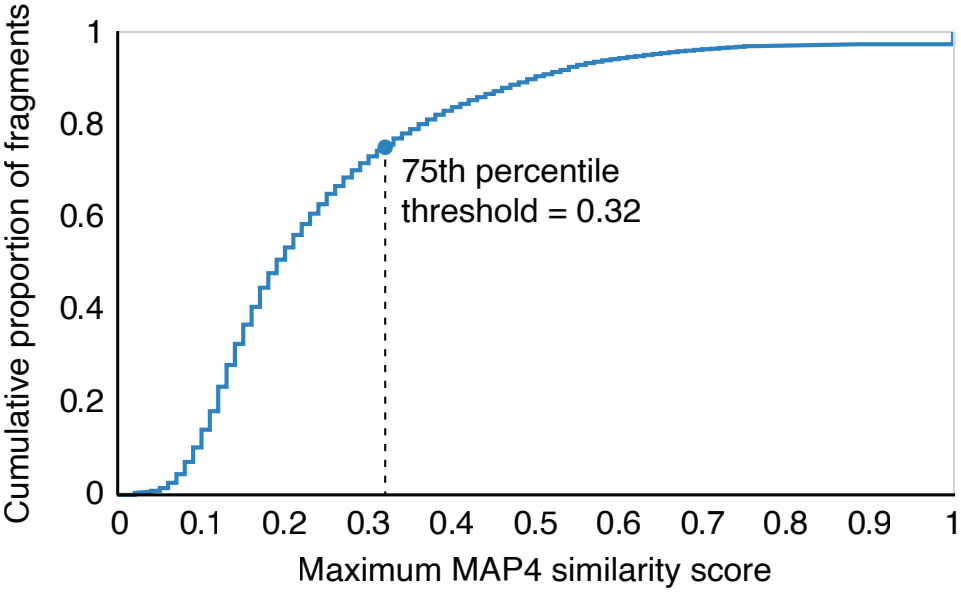

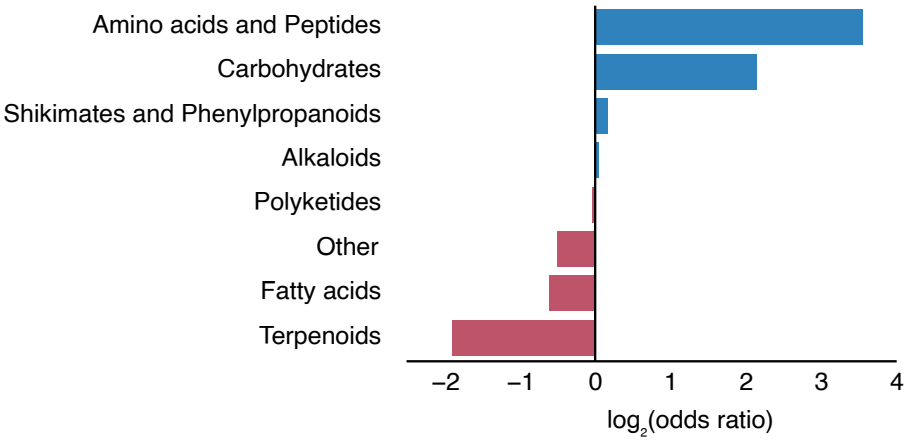

