## Supplementary information for "Graph-based decomposition of natural products into candidate biosynthetic units"

[1] Kypsele Labs, Barcelona, Spain.
[2] IDENER Research & Development A.I.E., Seville, Spain.


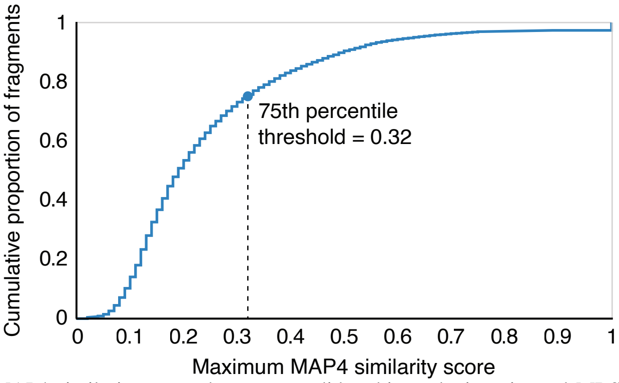


**Fig. S1** Distribution of best-match MAP4 similarity scores between candidate biosynthetic units and MRS reference compounds. The blue curve represents the empirical cumulative distribution of the highest similarity score obtained for each unit. The vertical dashed line marks the 75th percentile (0.32), selected as the threshold for similarity-based annotation.

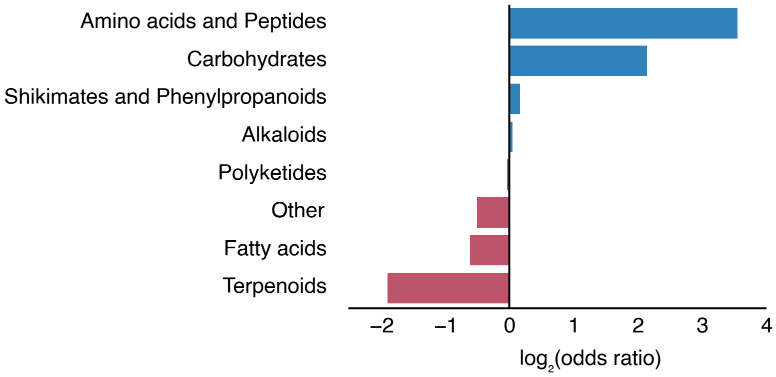


**Fig. S2** NPClassifier pathway enrichment among fragmented and unfragmented NP Atlas compounds. Horizontal bars represent $\log_2$ odds ratios from one-vs-rest enrichment tests comparing pathway frequencies between fragmented and unfragmented compounds. Positive values (blue) indicate enrichment among fragmented compounds, whereas negative values (red) indicate enrichment among unfragmented compounds.

| Compound | Geass | BRICS | Metabolic Disassembler |
| --- | --- | --- | --- |
| Enterobactin | 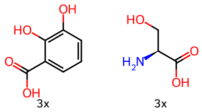 3x, 3x | 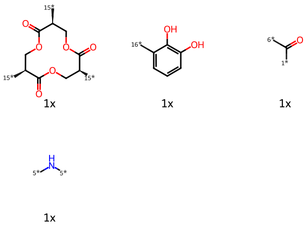 1x, 1x, 1x<br>1x | 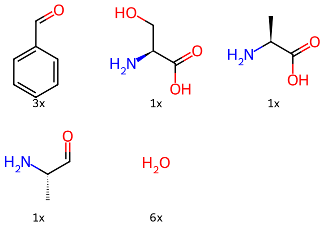 3x, 1x, 1x<br>1x, 6x |
| Salmochelin S4 | 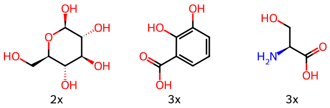 2x, 3x, 3x | 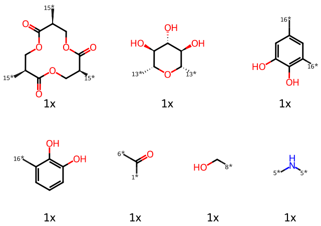 1x, 1x, 1x<br>1x, 1x, 1x, 1x | 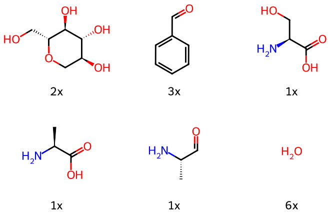 2x, 3x, 1x<br>1x, 1x, 6x |
| Cyclic trichrysobactin | 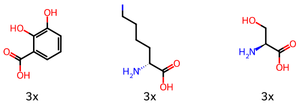 3x, 3x, 3x | 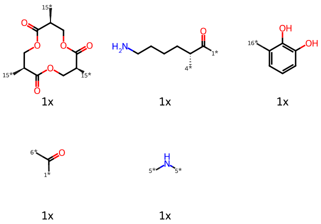 1x, 1x, 1x<br>1x, 1x | Fragments not available |
| Mirubactin | 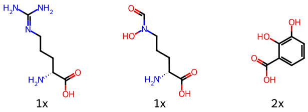 1x, 1x, 2x | 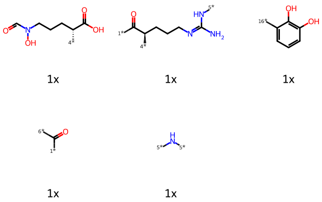 1x, 1x, 1x<br>1x, 1x | Fragments not available |

**Fig. S3** Comparison of molecular fragmentation outputs obtained using Geass, BRICS and Metabolic Disassembler for enterobactin, salmochelin S4, cyclic trichrysobactin and mirubactin. Identical fragments are displayed once, with labels indicating their multiplicity in the corresponding output. BRICS fragments retain dummy atoms marking cleavage sites. Fragments are indicated as unavailable where Metabolic Disassembler did not produce a complete result.

**Table S1** Enrichment of NPClassifier pathway classes among fragmented and unfragmented NP Atlas compounds. Counts show fragmented and unfragmented compounds for each class. Odds ratios and log2 odds ratios compare each class with all remaining compounds. FDR values are Benjamini-Hochberg adjusted Fisher's exact test P values.

| NPClassifier pathway | Fragmented | Unfragmented | Odds ratio | log2(OR) | FDR |
| --- | ---: | ---: | ---: | ---: | ---: |
| Amino acids and Peptides | 5522 | 393 | 11.68 | 3.55 | $< 0.001$ |
| Carbohydrates | 460 | 68 | 4.41 | 2.14 | $< 0.001$ |
| Shikimates and Phenylpropanoids | 1335 | 767 | 1.12 | 0.17 | 0.016 |
| Alkaloids | 3523 | 2199 | 1.03 | 0.05 | 0.310 |
| Polyketides | 7320 | 4770 | 0.98 | $-0.03$ | 0.310 |
| Other | 682 | 612 | 0.71 | $-0.50$ | $< 0.001$ |
| Fatty acids | 678 | 652 | 0.66 | $-0.61$ | $< 0.001$ |
| Terpenoids | 2645 | 4761 | 0.27 | $-1.89$ | $< 0.001$ |

**Table S2** Runtime and valid-output coverage for Geass, BRICS and Metabolic Disassembler across 10000 benchmark compounds. Runtime values are reported in seconds per molecule.

| Metric | Geass | BRICS | Met. Dis. |
| --- | ---: | ---: | ---: |
| Output coverage | 100% | 100% | 49.3% |
| Median runtime (s/mol) | 0.0298 | 0.00217 | 1.80 |
| Mean runtime (s/mol) | 0.0314 | 0.0615 | 8.15 |
| Standard deviation (s/mol) | 0.015 | 2.1 | 26 |
| 95th percentile runtime (s/mol) | 0.0582 | 0.0483 | 26.7 |
| Maximum runtime (s/mol) | 0.258 | 196 | 218 |

**Table S3** Fragmentation-output summary for Geass, BRICS and Metabolic Disassembler. Unsuccessful decompositions are excluded. Fragment counts are reported per molecule, while fragment size is summarised using mean atoms per fragment within each molecule.

| Metric | Geass | BRICS | Met. Dis. |
| --- | ---: | ---: | ---: |
| Mean fragments per molecule | 2.96 | 4.21 | 6.17 |
| Median fragments per molecule | 2 | 4 | 6 |
| Mean atoms per fragment | 16.6 | 11.3 | 3.92 |
| Median atoms per fragment | 14.0 | 9.33 | 3.67 |
